# Changes in visual attention towards landmarks during navigation with simulated peripheral vision loss

**DOI:** 10.64898/2026.12.08.772186

**Authors:** Sam Beech, Maggie K. McCracken, Jeanine K. Stefanucci, Bobby Bodenheimer, Sarah H. Creem-Regehr

## Abstract

Peripheral vision supports navigation by facilitating the detection and acquisition of spatial information from landmarks. Multiple landmarks provide a geometric reference frame that allows for more accurate navigation compared to single landmark environments. Although simulated peripheral vision loss often impairs navigation and visual search, it remains unclear whether these navigation impairments occur because the full spatial landmark configuration information is acquired less efficiently or because landmarks are missed meaning that insufficient spatial information is ultimately acquired. Participants completed an ambulatory virtual reality homing task in an environment containing three landmarks while viewing through a gaze-contingent aperture that limited the maximum number of landmarks visible within a single fixation: 110° (all three landmarks), 30° (two landmarks), or 20° (one landmark). Restricting peripheral vision did not impair navigation accuracy or homing-path characteristics. However, peripheral vision restriction altered visual search, with shorter saccades, longer fixation durations, increased time taken to fixate all three landmarks during encoding, and greater spread of fixations across landmarks in the 20° group. A greater proportion of the trial spent fixating the landmarks during encoding was associated with reduced navigation error across all groups, whereas during homing, greater landmark fixation was associated with reduced navigation error only in the 30° and 20° groups. Thus, direct landmark fixation became important during navigation when landmarks could not be monitored using peripheral vision. These findings indicate that simulated peripheral vision loss reduced the efficiency, but not the success, of acquiring spatial information from landmarks, with participants ultimately acquiring sufficient information for accurate self-localization.

## INTRODUCTION

The human visual field extends approximately 200° horizontally under binocular viewing, allowing visual information to be acquired from a broad area of the environment (Traquair, 1927; Ruia & Tripathy, 2025). Although high-acuity processing is limited to the central ∼5° surrounding fixation, with visual resolution declining rapidly with increasing eccentricity (Rovamo & Virsu, 1979; Strasburger et al., 2011), the lower resolution peripheral field encompasses the vast majority of the remaining visual field and supports the detection of objects and environmental features beyond fixation (Lleras et al., 2022). This broad sampling of visual information is particularly important for spatial navigation, as successful navigation depends on extracting spatial information from the surrounding environment to maintain orientation and reach desired destinations.

S*patial updating* of one’s position with respect to locations in the environment while navigating (Loomis et al. 1999) is a multisensory process that relies on external visual cues and internal body-based self-motion cues. Visual landmarks – visually salient objects – provide immediate spatial information about position and orientation relative to the environment (Bates & Wolbers, 2014; Chan et al., 2012; Nardini et al., 2008; Newman et al., 2023), whereas cumulatively acquired proprioceptive and vestibular body-based cues signal the distance and direction of travel relative to an origin point (Cullen, 2019; Loomis et al., 1993). These sources of spatial information are integrated into a single estimate of position, with greater reliance placed on the cues that provide more precise estimates (Chen et al., 2017; Cheng et al., 2007; Fetsch et al., 2009; Newman et al., 2023; Sjolund et al., 2018). Studies comparing the precision of these sensory modalities in spatial updating tasks frequently show that visual landmarks provide the most precise estimates of position (Beech et al., 2026; McCracken et al., 2025; Shayman et al., 2024a). Therefore, vision appears to be a dominant source of information for navigation, with landmarks playing a critical role in supporting accurate spatial estimates (Foo et al., 2005).

The effectiveness of visual landmarks for navigation depends on both their spatial configuration and whether visual attention is allocated to them. Individual landmarks can support navigation by acting as beacons or local reference points relative to a desired position (Hardt & Nadel, 2009; Waller & Lippa, 2007; Chan et al., 2012). However, navigational environments typically include multiple landmarks, whose spatial relationships provide a geometric reference frame that allows for more precise estimates of position and orientation than can be obtained from isolated landmarks (Waller & Lippa, 2007; Chan et al., 2012; Ekstrom et al., 2014). For landmarks to contribute to navigation, however, they must first be attended to in order to extract spatial information. Consequently, whether visual attention is deployed to landmarks influences how effectively they are used during navigation. Kiefer et al. (2014) found that more accurate self-localization was associated with greater fixation on spatially informative landmarks. Additionally, increased landmark fixation during navigation resulted in reduced spatial error when pointing to remembered locations (Zhao et al., 2026). Together, these findings suggest that direct visual attention to landmarks is important for effective spatial updating during navigation.

Peripheral vision is critical for efficiently detecting and localizing potentially informative landmarks within the environment because it provides continuous, simultaneous access to a broad spatial area. Even brief visual exposure to a scene provides sufficient information to identify and spatially localize informative landmarks without directly fixating them (Torralba et al., 2006; Wijntjes & Rosenholtz, 2018). Peripheral vision can then guide eye movements toward these landmarks for detailed foveal inspection, enabling navigators to acquire the spatial information to estimate their position within the environment (Lleras et al., 2022; Yamamoto & Philbeck, 2012). In addition, peripheral vision allows observers to maintain awareness of landmarks beyond the current point of fixation (Marigold & Patla, 2008; Matthis et al., 2018), supporting continuous spatial orientation even when gaze is directed elsewhere (Vater et al., 2022). Together, these complementary functions enable navigators to detect, monitor, and localize landmarks throughout movement, making peripheral vision a critical component of successful navigation.

Accordingly, loss of the peripheral visual field through simulated restrictions produces systematic changes in eye movements that reduce the efficiency with which visual information is acquired from the environment. During natural scene viewing, simulated peripheral vision loss produces shorter saccades and reduced fixation dispersion, indicating more constrained visual sampling of the environment (Asfaw et al., 2020; Foulsham et al., 2011). Similar effects have been reported during screen-based visual search, where reductions in visual-field size produce shorter saccades, longer fixation durations, and slower target detection times (Cornelissen et al., 2005; David et al., 2020; Nuthmann, 2014). These changes likely arise because restricting peripheral vision limits the amount of information available beyond fixation. As the gaze-contingent field of view moves with each eye movement, new regions of the environment are progressively revealed, encouraging a sequence of shorter saccades to explore the scene. Consequently, visual information with restricted viewing is acquired less efficiently than under unrestricted viewing and is sometimes even missed.

Consistent with the role of peripheral vision in acquiring spatial information from the environment, simulated peripheral vision loss has also been shown to impair spatial navigation. Studies using pinhole goggles have shown that memory for room layouts is impaired when vision is restricted to a 3° aperture (Yamamoto & Philbeck, 2012). Memory for larger-scale environments is similarly affected, with impairments in memory for landmark locations emerging with 4° apertures in grid-like office buildings and 10° apertures in more complex, unpredictable environments (Barhorst-Cates et al., 2016, 2019). Similar findings have been reported using gaze-contingent visual-field restriction in virtual reality. Fortenbaugh et al. (2007) observed progressively poorer memory for landmark locations as visual-field diameter decreased from 40° to 10°, whereas Hassan et al. (2007) identified critical visual-field thresholds of 32.1°, 18.4°, and 10.9° for efficient navigation in environments with low-, medium-, and high-contrast visual features. Collectively, these findings demonstrate that navigation becomes progressively impaired as peripheral vision is restricted, suggesting that successful navigation depends on the ability to efficiently acquire and remember spatial information from visual landmarks.

Although restricting peripheral vision consistently alters visual search and impairs navigation, the relationship between these effects remains poorly understood. Most studies have examined visual search or navigation performance independently, leaving an open question as to whether navigation impairments arise because relevant spatial information is acquired less efficiently or not acquired at all. However, recent work using immersive virtual reality has begun to examine visual search and navigation together, providing new insight into how changes in visual information acquisition affect navigation performance. Veerkamp et al. (2025) reported that simulated peripheral vision loss restricted visual search, slowed target detection, and reduced travel path efficiency in a virtual grocery store. A subsequent study demonstrated broader visual search and faster detection when locating previously encountered objects (Veerkamp et al., 2026), suggesting that spatial information acquired during an initial search was retained despite restricted peripheral vision. Importantly, this grocery store paradigm required participants to visually locate target objects before progressing through the task, meaning that visual attention was necessarily directed toward task-relevant objects. During navigation, however, observers are often not required to directly fixate every available landmark, and instead selectively deploy visual attention to acquire the spatial information needed to navigate (Kiefer et al., 2014; Zhao et al., 2026). It remains unclear how peripheral vision loss alters this deployment of visual attention toward landmarks during navigation, and whether these changes are associated with navigation performance.

To address this gap, the present study examined how gaze-contingent simulated peripheral vision loss influences visual search, fixation on landmarks, and navigation during an ambulatory VR homing task. Participants navigated within a virtual environment containing three proximal landmarks and then estimated the location of a previously visited target (Beech et al., 2026; McCracken et al., 2025; Shayman et al., 2024a, 2024b). Participants viewed the environment through a gaze-contingent aperture that systematically manipulated the maximum number of landmarks that could be viewed simultaneously within a single fixation: 110° (no aperture – full HMD field of view) allowed all three landmarks to be visible within a single fixation, the 30° aperture allowed two, and the 20° aperture allowed one. Navigation was completed under three sensory cue conditions (Full Cues, Vision Only, and Body-based Only) that isolated different sources of spatial information. We made three primary predictions:

We predicted that restricting peripheral vision would first alter visual search behavior, resulting in reduced saccadic amplitudes, longer fixation durations, and a narrower spatial distribution of fixations. Peripheral vision restricted was expected to reduce the efficiency of landmark acquisition, evidenced by less time spent fixating landmarks, and longer times taken to view all three landmarks. Additionally, we expected peripheral vision restriction to lead to missed landmarks, evidenced through fewer landmarks viewed per trial. Consequently, we predicted that navigation would be impaired as peripheral vision was restricted in conditions in which visual landmarks were available to support homing (Full Cues and Vision Only), resulting in less accurate spatial estimates and less direct navigation paths. Finally, we conducted exploratory analyses examining whether individual differences in landmark viewing behavior were associated with navigation performance across visual field conditions.

## MATERIALS and METHODS

### Participants

Fifty-four participants were recruited to complete the study; however, three were removed due to poor eye-tracking precision (calibration failed in the VIVE software). The final sample consisted of 51 participants, with 17 assigned to each visual field group: 110° (Male = 5, Female = 12, Mean Age = 21.89), 30° (Male = 4, Female = 13, Mean Age = 19.89), and 20° (Male = 5, Female = 12, Mean Age = 21.17). Participants were required to be aged between 18 and 50 years old, have normal or corrected-to-normal vision (minimum acuity = 20/40), and be able to walk independently. Exclusion criteria included any current or past neurological, musculoskeletal, or vestibular conditions affecting balance; a history of seizures or cardiac conditions; current pregnancy; or meeting criteria for moderate-to-severe substance use disorder within the past month as defined by the DSM-5. Participants were recruited from the undergraduate psychology participant pool at the University of Utah and received course credit for participation. Written informed consent was obtained from all participants prior to testing. The study was approved by the University of Utah Institutional Review Board (IRB_00156396).

Participants were recruited as part of a larger study investigating the effects of peripheral vision loss on multisensory cue integration for navigation. The larger study included an additional homing condition involving spatial conflict between visual and body-based cues. This condition is not reported here because it is not a measure of navigation accuracy but instead quantifies sensory cue weighting (see Newman et al., 2023), which is not a focus of the current work. An a priori power analysis based on the medium effect sizes reported in comparable navigation studies (Bates & Wolbers, 2014) indicated that a sample of 45 participants (15 per group) would provide 95% power to detect between- and within-subject effects (α = .05, sphericity correction = 1, three groups, four repeated measurements). To account for potential participant attrition and technical issues associated with VR testing, the target sample size was conservatively increased to 54 participants (18 per group). Following the exclusion of three participants, the final sample of 51 participants (17 per group) remained above the required sample size.

### Materials and Peripheral Visual Field Loss Simulation

The virtual environment was presented using an HTC VIVE Pro Eye head-mounted display (HMD; 90 Hz refresh rate). The HMD incorporated binocular near-infrared eye tracking sampled at 120 Hz, with a manufacturer-reported spatial accuracy of 0.5°–1.1°. The eye tracker was calibrated for each participant using the standard VIVE five-point calibration procedure following adjustment of the headset position and interpupillary distance. Because the HMD fully occluded the surrounding physical environment, the virtual display served as the sole source of visual information throughout testing.

Peripheral vision loss was simulated using a gaze-contingent black plane containing a circular aperture positioned 1 m in front of the participant (Figure 1). The center of the aperture continuously tracked the participant’s gaze, and the plane was oriented perpendicular to the head-centered gaze vector. Aperture diameter was set to 30° (53.6 cm at 1 meter viewing distance) or 20° (35.3 cm at 1 meter viewing distance), to allow a maximum of two landmarks or one landmark, respectively, to be observed in full from the starting position. From the starting point, one full landmark (stem and sign) subtended 17.2°, the full Frog-Duck pair subtended 26.8°, and the complete Dog-Frog-Duck configuration subtended 52.8°. With the 20° aperture, each landmark could be viewed in full, but participants could not observe two or more landmarks simultaneously. With the 30° aperture, the Frog-Duck pair could be viewed in full from the starting position but the Dog-Frog pair could not be viewed simultaneously. This was done because full sight of both the Dog-Frog pair and the Frog-Duck pair could allow the Frog landmark to serve as a stable reference between each fixation to support transsaccadic integration (Findlay & Gilchrist, 2003), which could have limited the effect of the vision restriction. In the 110° (i.e., field of view of the headset without black plane), all three landmarks could be simultaneously viewed. Due to the aperture being presented as a single object in the virtual environment to both eyes, the actual field of view through 20° and 30° apertures could vary horizontally between participants due to differences in their interpupillary distance. However, at the minimum HMD distance (∼61mm) and the upper range of testing (68.5mm; Figure 1), these manipulations remained consistent in the number of landmarks that could be viewed.

**Figure 1:**
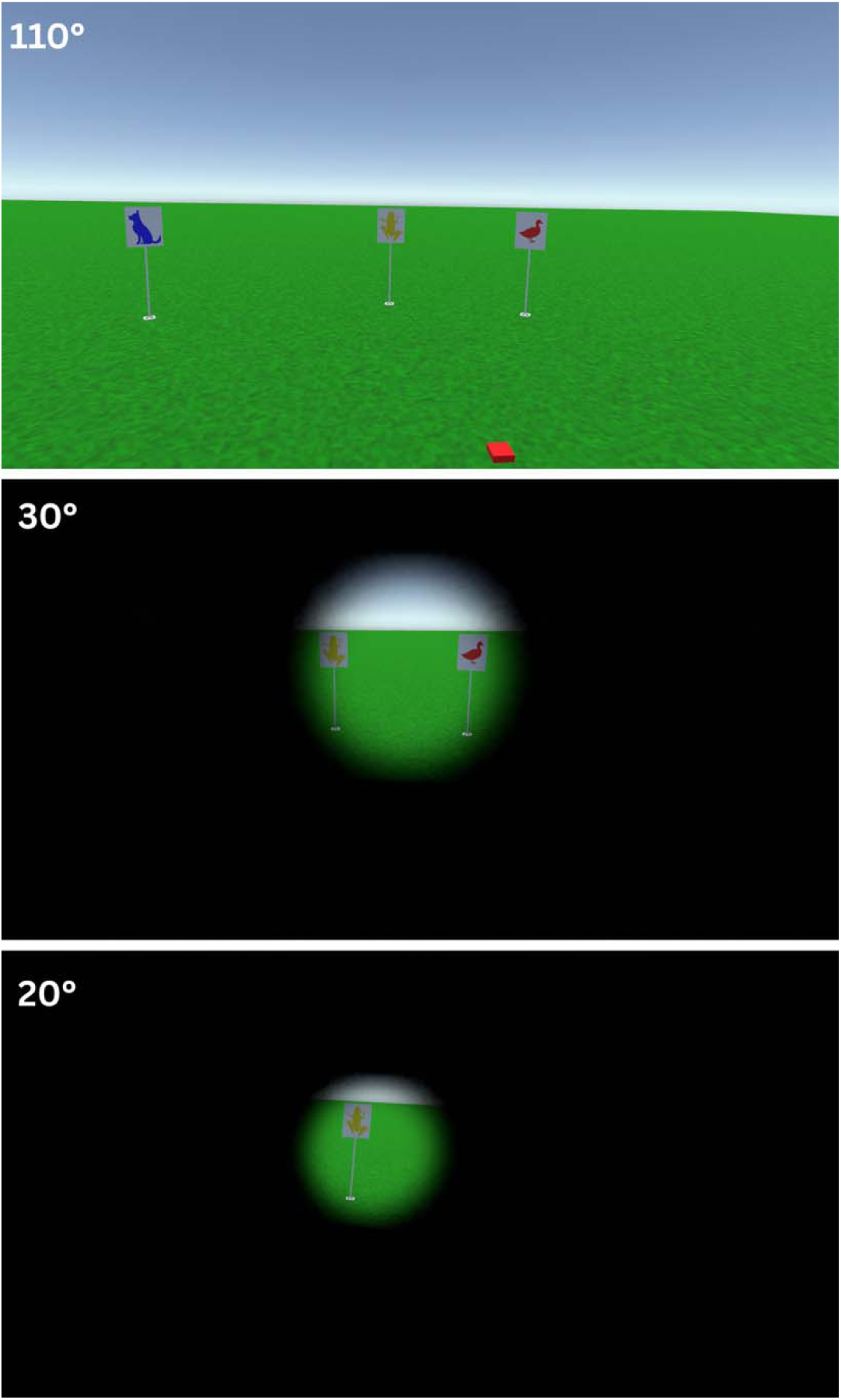
Participant view from the starting position across the three visual field conditions.

### Procedures

Participants first completed screening questionnaires, a Snellen visual acuity assessment, and a vestibular assessment (30 seconds eyes-closed standing balance on a foam pad) to confirm eligibility. They were then escorted to the testing space while blindfolded to prevent exposure to the real physical space. Participants were fitted with the HMD, VIVE Trackers 3.0 on the lumbar region (L5/S1 joint) and ankles (lateral malleoli), and earphones delivering white noise to minimize external auditory spatial cues. The VIVE eye tracker calibration program was then performed. Some participants with corrected-to-normal vison wore glasses, which could interfere with the tracking accuracy. Additionally, the minimum interpupillary distance for the HMD was 61mm, meaning some participants whose distances were below this value could have reduced tracking precision. Participants who failed the calibration procedure three times were excluded from participation. Following successful calibration, the virtual environment was loaded with the assigned visual field condition.

The virtual environment was developed in Unity (build 2020.3.25f1) and run using SteamVR (Version 1.27.5). To begin, the participants were instructed to walk to the starting point (Figure 2 – Gold Star). Each trial followed the same structure. In the *encoding phase*, the participant walked in sequence to the ground markers (black-red-blue) while the three landmarks were displayed in the background. After reaching the blue marker, the HMD went black for ten seconds and the ground markers were removed. During this blackout, one of three homing conditions was implemented: **Full Cues** – there was no manipulation, leaving both external visual cues and internal body-based proprioceptive and vestibular self-motion cues to support navigation; **Vision Only** – where participants were rotated in a chair to disrupt accumulated body-based vestibular and proprioceptive spatial cues, leaving only visual landmarks to guide navigation. This approach has been validated in previous research (Bates & Wolbers, 2014; Chen et al., 2017; Shayman et al., 2024a); and **Body-based Only** – where the visual landmarks were fully removed from the environment, leaving only vestibular and proprioceptive feedback to support navigation. Following the manipulations, the *homing phase* began, where participants were asked to walk to their perceived location of the black marker. Once this response was recorded, the display was again blacked out, participants were guided back to the start position, and the next trial began. An experimenter remained alongside participants throughout testing and intervened if the participant approached the real-world boundary.

**Figure 2:**
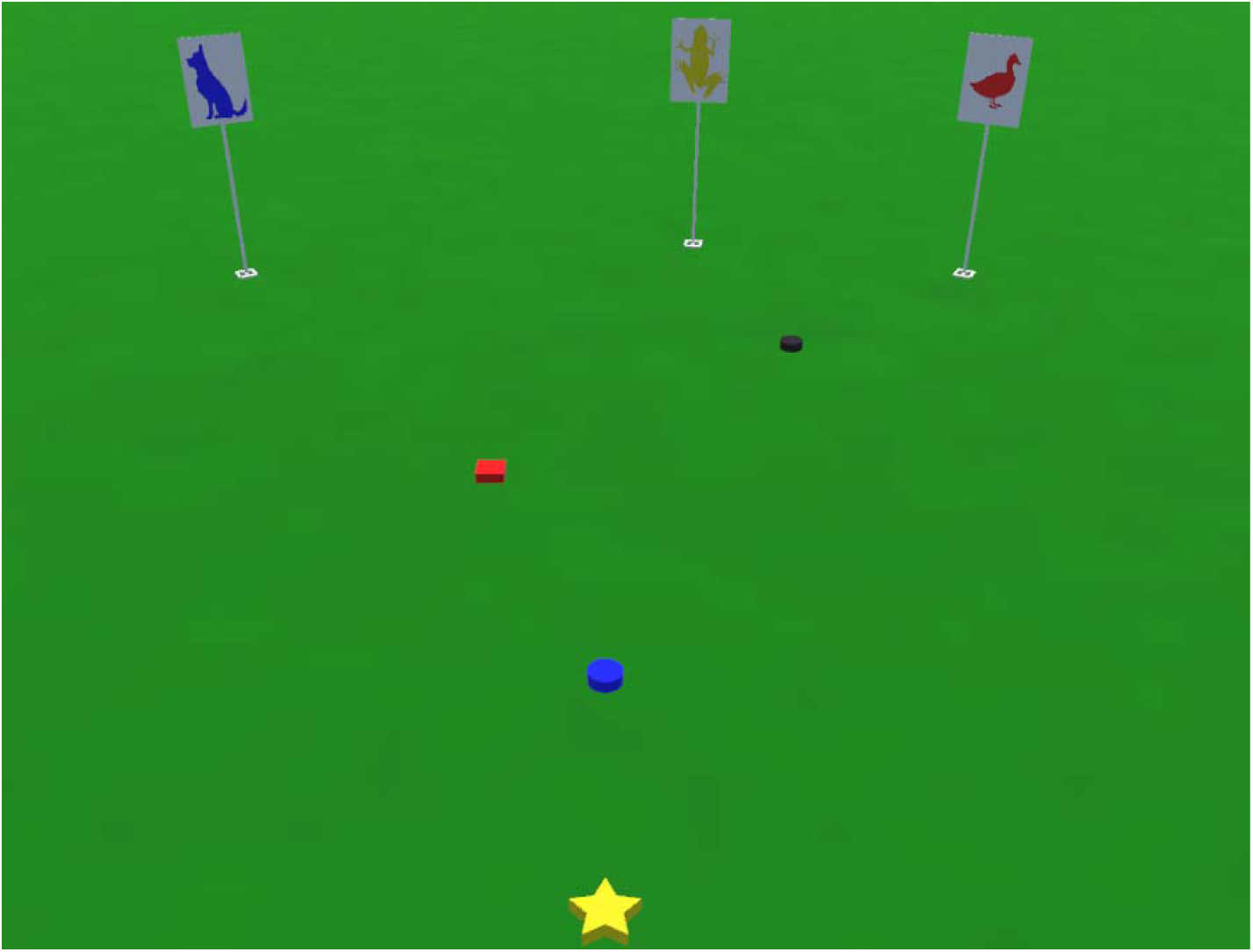
View of an example trial. The trial begins at the gold star. The participants walk to the three ground markers in sequence (Black-Red-Blue) while the landmarks are displayed in the background. At the blue marker, the ground markers are removed, and the participant must then walk to their estimated position of the black marker.

### Spatial layout and trial configuration

The spatial layout of the homing task is shown in Figure 3. The blue ground marker remained fixed directly in front of the starting position, whereas the locations of the black (homing target) and red markers varied across trials. During the homing phase, each of the three visual landmarks was positioned 4.5 m from the blue marker. Each landmark comprises a slim pole extending vertically from the ground, with the sign (0.36m x 50cm) oriented facing toward the blue marker (coordinates 0, 0; Figure 3). Together, the sign and pole were 1.45m tall. The black marker was located 1.5–3.0 m from the blue marker with an angular deviation of ±60°. Individual path segments during the encoding phase ranged from 1.5 to 4.0 m. The physical testing space measured 8 × 9 m, providing a minimum clearance of 1.5 m between the homing target and the boundaries of the room.

**Figure 3:**
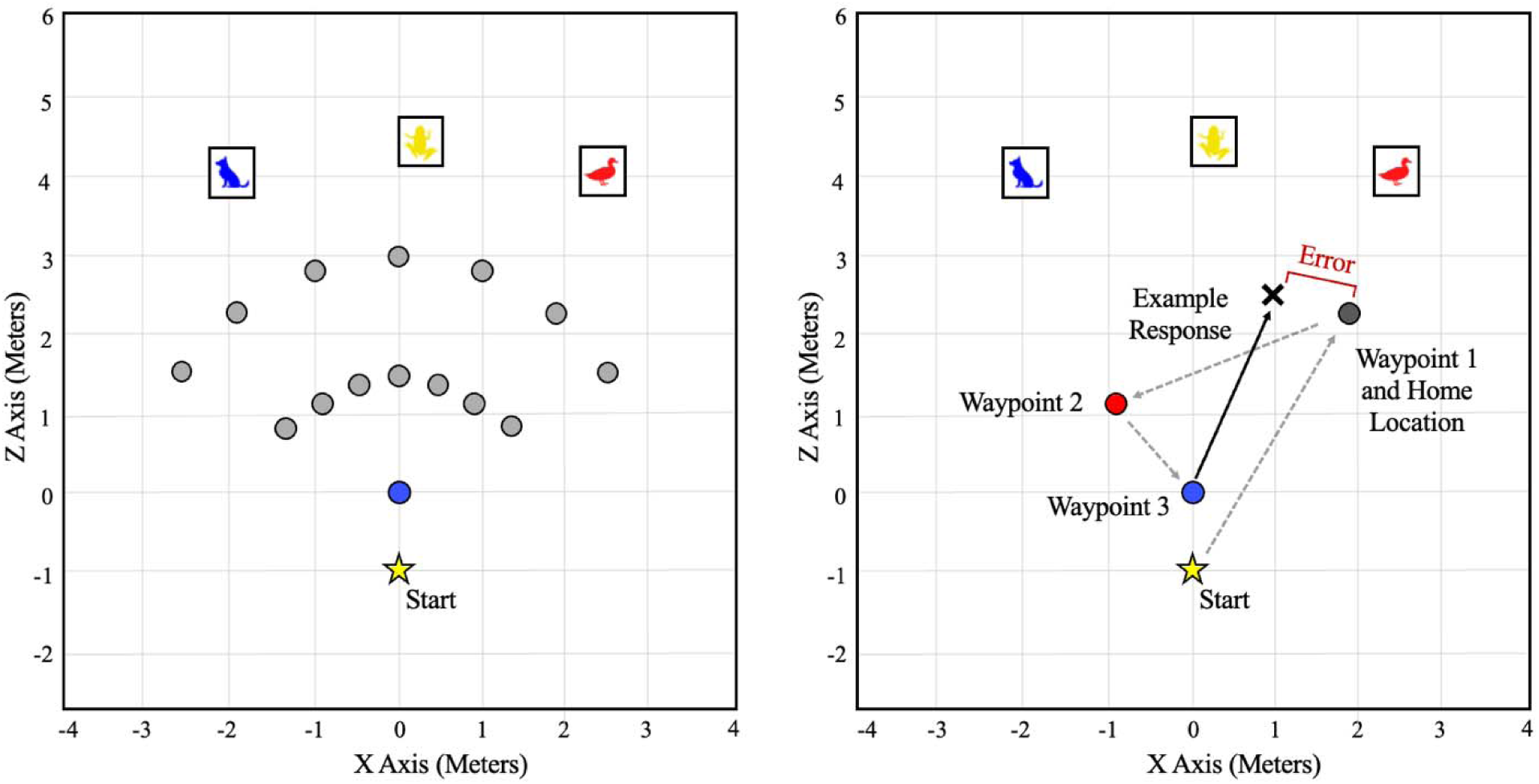
Top-down trial arrangement schematic. The left schematic depicts all potential configurations for the black and red markers (i.e., waypoints 1 and 2 from Figure 1), but the blue position (waypoint 3) remained unchanged. The right schematic shows the path from a represntitive trial.

Participants completed 45 trials across two sessions. The first session began with three practice trials (one in each homing condition) using two unique encoding paths, which were excluded from analysis. Participants then completed seven unique encoding paths once in each condition, for a total of 21 experimental trials. Trial order was randomized prior to data collection, and all participants completed the same sequence. To minimize fatigue associated with prolonged VR exposure, participants were given a 5-minute break outside of the virtual environment in a different room before beginning session two. Participants were then refitted with the HMD, trackers, and earphones, the eye tracker was recalibrated, and they repeated the same 21 experimental trials in the same order, without the practice trials.

A maximum of 42 experimental trials (14 per homing condition) could be completed across the two sessions. Trials were discarded if the experimenter had to stop the participant from walking into a real-world object, the experimenter reilluminated the HMD or saved the homing position too early (i.e., experimenter error), the participant ignored the instructions, or technical difficulties occurred (HMD or computer crash). In total, there were 690 trials in the Full Cues condition (110° = 231, 30° = 232, 20° = 227), 680 trials in the Vision Only condition (110° = 233, 30° = 228, 20° = 219), and 678 trials in the Body-based Only condition (110° = 228, 30° = 224, 20° = 226).

### Measured outcomes and data preprocessing

#### Navigation error

The position and orientation of the HMD were recorded at 90 Hz throughout each trial. When participants indicated their final homing response, the HMD position was saved and used to quantify **navigation error** as the horizontal (XZ plane) Euclidean distance between the estimated and actual locations of the black marker.

#### Navigation path metrics

Characteristics of the homing path were calculated from low-pass filtered (4th-order Butterworth, 6 Hz cutoff) HMD position data within the horizontal (XZ) plane following movement onset, defined as the first step calculated using the ankle and lumbar trackers through a coordinate-based gait segmentation approach (see Beech et al., 2026). **Path length** quantified the total distance in meters travelled during the homing response. **Path efficiency** quantified the directness of the route by taking the ratio of the Euclidean distance between the start and end locations to the total distance travelled, with values closer to 1 indicating more direct navigation. **Integrated path curvature** quantified the cumulative deviation from linear movement, which was then standardized to 1-meter, with larger values indicating more turning and directional adjustments during navigation. **Path jerk** was quantified using log dimensionless jerk (**LDLJ**), a measure derived from changes in movement acceleration that quantifies movement smoothness, with larger values (i.e., more positive) indicating more coordinated movement. Finally, **speed variability** quantified the consistency of walking speed throughout navigation, with higher values indicating greater fluctuations in movement speed.

#### Eye Tracking

The HMD sampled eye position at 120 Hz to control the gaze-contingent aperture to the native HMD refresh rate (90Hz). The VIVE Pro Eye HMD outputs eye-tracking data as the gaze origin and gaze vector for each eye within the virtual space. This information is used within our Unity program to construct a head-centered gaze vector. For analysis, the horizontal (yaw) and vertical (pitch) angular position of the eyes, in degrees, relative to the HMD were reconstructed offline using this gaze vector and the HMD orientation within the virtual space. Because gaze samples used for analysis were derived from information in the rendering cycle, the reconstructed eye-position signal was available at 90 Hz. These position data were filtered with a 5-sample median filter to remove large blink-related spikes, followed by a second-order Savitzky–Golay filter (7-sample window) to reduce high-frequency noise while preserving eye-movement dynamics. This filtering approach was adapted from Veerkamp et al. (2025), who used a Savitzky–Golay filter with a 5-sample filter to smooth raw angular eye positions. We used a slightly longer Savitzky–Golay window because our analyzed series was sampled at 90 Hz rather than the 120 Hz reported by Veerkamp et al., meaning each sample was noisier and a wider window was needed to achieve comparable smoothing.

Saccades were identified using a velocity-based algorithm with hysteresis thresholds. A saccade was initiated when resultant eye velocity exceeded 35°/s and terminated when velocity fell below 20°/s. Saccades lasting less than 20 ms or with amplitudes below 3° were excluded, and saccades separated by less than 35 ms were merged. The minimum amplitude and duration criterion were selected to reduce the likelihood that eye-tracker noise would be misclassified as volitional saccades (Callahan-Flintoft et al., 2021). Because the virtual environment contained no moving objects for smooth pursuit, all periods between saccades were classified as fixations. Fixations shorter than 60 ms were excluded because such brief periods are unlikely to support meaningful visual processing.

Various metrics were calculated to quantify visual search behavior for each trial. **Saccade amplitude** was defined as the mean angular shift (°) in fixation. **Fixation duration** was defined as the mean duration of each unique fixation. **Fixation dispersion** was quantified using the Bivariate Contour Ellipse Area (**BCEA-95**), which estimates the spatial distribution of the head-centered eye-position samples during fixation periods. BCEA was calculated as the area encompassing 95% of the fixation-sample distribution. BCEA-95 is reported in deg^2^, with larger values indicating a wider spatial distribution of fixations.

#### Landmark Fixation

To quantify landmark fixation, the gaze vector was used to determine whether each landmark fell within the central visual field, defined as a 5° radius surrounding the point of fixation, which approximates the outer limit of the parafoveal region supporting high-acuity perception (Bouma, 1970). This liberal threshold for central vision was taken to accommodate the spatial accuracy of VR eye tracking. For each sample, the minimum angular separation between the gaze vector and any point on the landmark was calculated: the vertical stem (0.02m wide x 0.95m tall) and the rectangular sign (0.36 m wide × 0.5 m tall) giving a combined height of 1.45 m. The sign face was oriented toward the blue marker (0, 0). A dense grid of points was sampled across both the stem and the oriented sign face; the minimum angular distance from the gaze vector to any of these points was retained. A landmark was classified as being fixated for a given sample when this minimum angular separation was less than 5°. Four measures were derived from these landmark-fixation classifications. **Landmark fixation proportion** was defined as the proportion of the homing phase during which at least one landmark was fixated. **Time to fixate all three landmarks** was defined as the elapsed time until each of the three landmarks had been fixated at least once. **The number of landmarks fixated** was defined as the total number of unique landmarks fixated during the homing phase. To quantify the distribution of fixation across the three landmarks, the **maximum single-landmark fixation proportion** was calculated by taking every frame in which a landmark was fixated, calculating the proportion of this time spent fixating each individual landmark, and taking the proportion of the greatest value. For example, in a circumstance with Landmark 1 = 0.05, Landmark 2 = 0.10, and Landmark 3 = 0.85, the taken value for maximum single-landmark fixation proportion would be 0.85.

### Statistical Analysis

A series of linear mixed-effects models (LMMs) were used to examine the effects of Visual Field Group (110°, 30°, 20°) and Homing Condition (Full Cues, Vision Only, Body-based Only) on navigation, eye movements, and landmark fixation. Models included Visual Field Group, Homing Condition, and their interaction as fixed effects, with Participant included as a random effect with random intercepts and slopes to account for repeated observations within individuals. Significant main effects were followed by Holm–Bonferroni-adjusted pairwise comparisons between levels of the corresponding factor. Because the Homing Condition manipulation occurred only during the homing phase, Homing Condition effects were not expected during encoding. Accordingly, significant Homing Condition effects from the encoding phase analyses are presented and discussed in the **Appendix**. Significant Visual Field Group × Homing Condition interactions were examined using Holm–Bonferroni-adjusted pairwise comparisons between visual field groups within each homing condition. For ease of reading, only significant post-hoc comparisons are reported in full, non-significant results are reported descriptively with the full statistical outputs moved to the **Appendix**.

To examine the relationship between landmark fixation and navigation error, additional LMMs were completed. Navigation error served as the dependent variable, with Visual Field Group, Homing Condition, the landmark viewing measure, and the interaction between Visual Field Group and the landmark viewing measure included as fixed effects. For the encoding phase analyses, all three homing conditions were included. However, because landmarks were absent during the homing phase of the Body-based Only condition, only the Full Cues and Vision Only conditions were included in the homing phase analyses. Participant was included as a random effect with random intercepts and slopes to account for repeated observations within individuals. Because the main effects of Visual Field Group and Homing Condition on navigation error are reported in the primary analyses, only the main effect of the landmark viewing measure and its interaction with Visual Field Group are reported for these association analyses. Significant interactions were followed by separate models for each visual field group to determine how the landmark viewing measure was associated with navigation error within each group. All analyses were conducted in JASP (Version 0.19.1; University of Amsterdam, 2024) using a random seed of 212 and an alpha level of .05.

Additionally, as frequentist statistics cannot provide evidence to support the absence of an effect, we completed an additional Bayes factor (BF₀₁) analysis for each main effect (visual field group and homing condition) and their interaction. BF₀₁ quantifies how much more likely the observed data are under the null hypothesis compared to the alternative hypothesis. We use Kass & Raftery’s (1995) guidelines, wherein a BF₀₁ greater 3 indicates strong evidence for the null hypothesis, and values smaller than 0.3 indicate strong evidence in favor of the alternative hypothesis. All Bayes analyses followed the structure of their corresponding frequentist analysis design and used a Cauchy prior (r = 0.707). This prior places greater weight on medium-to-large effects and may therefore return inconclusive factors for small effects.

## RESULTS

### Eye movements

#### Encoding Phase

We hypothesized that restricting peripheral vision would constrain eye movements. Consistent with this prediction, the 20° visual field group displayed smaller saccade amplitudes and longer fixation durations than the 30° and 110° visual field groups (Figure 4).

**Figure 4:**
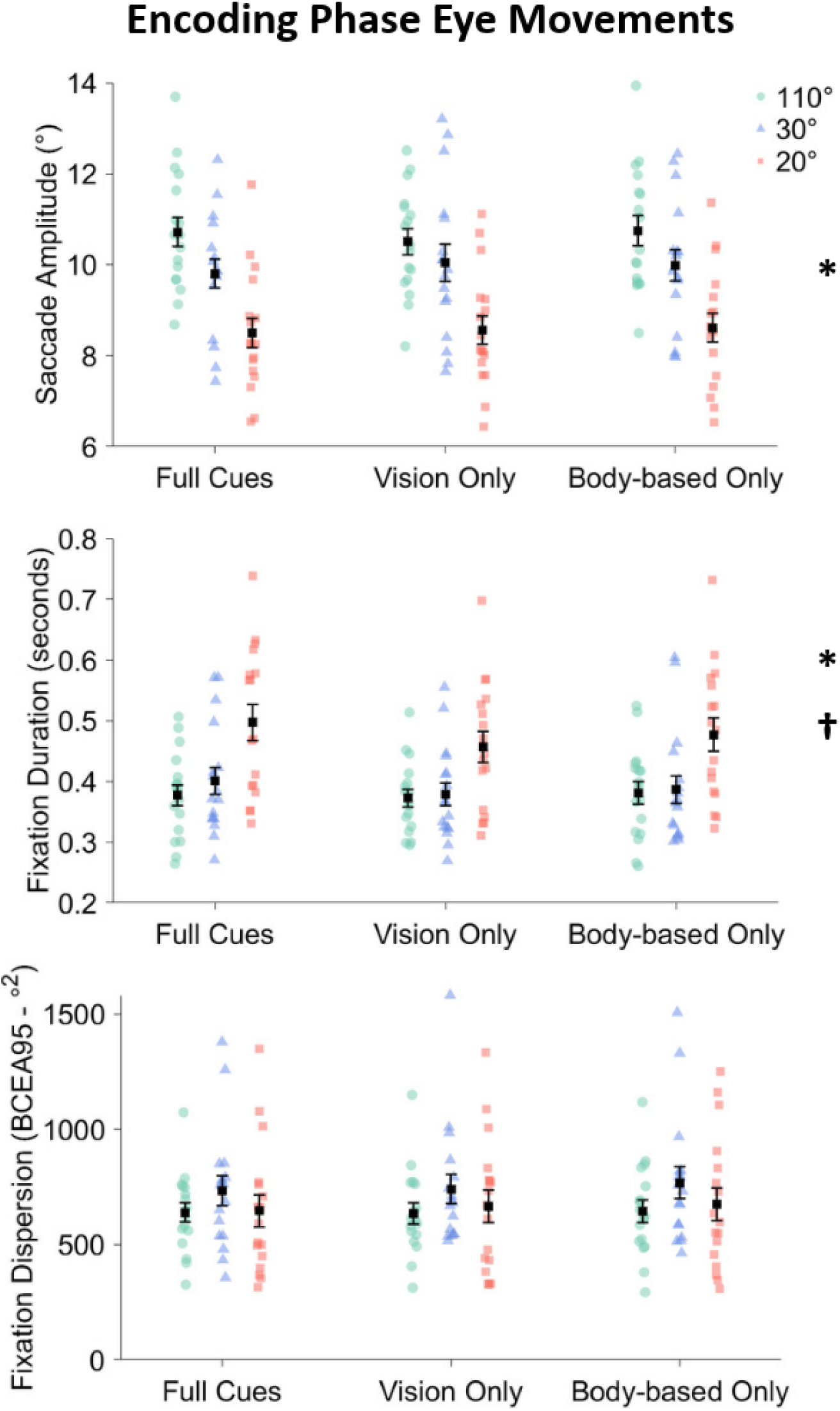
Encoding phase eye movement metrics. Each data point represents a participant average. The black squares with error bars indicate group means ± SEM. An asterisk (*) denotes a significant main effect of group, and a dagger (†) denotes a significant main effect of condition.

The average *saccade amplitude* significantly differed between the visual field groups, F(2, 48.00) = 10.96, p < .001, BF₀₁ = 0.005. The average saccade amplitude in the 20° group was 2.1° shorter than in the 110° group, t(48.00) = 4.60, p < .001, and 1.4° shorter than in the 30° group, t(48.03) = 3.04, p = .008. No significant difference was observed between the 110° and 30° groups. Saccade amplitude during encoding did not significantly differ between homing conditions, F(2, 1357.06) = 0.92, p = .399, BF₀₁ = 117.634, and there was no significant interaction between visual field group and homing condition, F(4, 1389.27) = 1.14, p = .335, BF₀₁ = 462.723.

The average *fixation duration* significantly differed between the visual field groups, F(2, 47.96) = 6.28, p = .004, BF₀₁ = 0.102. The average fixation duration in the 20° group was 0.10 seconds longer than in the 110° group, t(47.97) = 3.25, p = .006, and 0.09 seconds longer than in the 30° group, t(47.99) = 2.85, p = .013. The average fixation duration did not significantly differ between the 30° and 110° groups.

Additionally, the average fixation duration significantly differed across homing conditions, F(2, 295.10) = 7.44, p < .001, BF₀₁ = 1.548 (see **Appendix**). There was no significant interaction between visual field group and homing condition, F(4, 350.81) = 1.67, p = .156, BF₀₁ = 207.545.

Fixation dispersion (BCEA-95) did not significantly differ between the visual field groups, F(2, 48.00) = 0.91, p = .411, BF₀₁ = 5.918, or between homing conditions, F(2, 930.15) = 1.15, p = .316, BF₀₁ = 99.082. There was also no significant interaction between visual field group and homing condition, F(4, 958.08) = 0.23, p = .919, BF₀₁ = 1356.133.

#### Homing Phase

We also expected peripheral vision restriction to result in more constrained eye movement behavior during the homing phase, but the findings were mixed: peripheral vision restriction reduced saccade amplitudes but the 30° group showed increased fixation dispersions (Figure 5).

**Figure 5:**
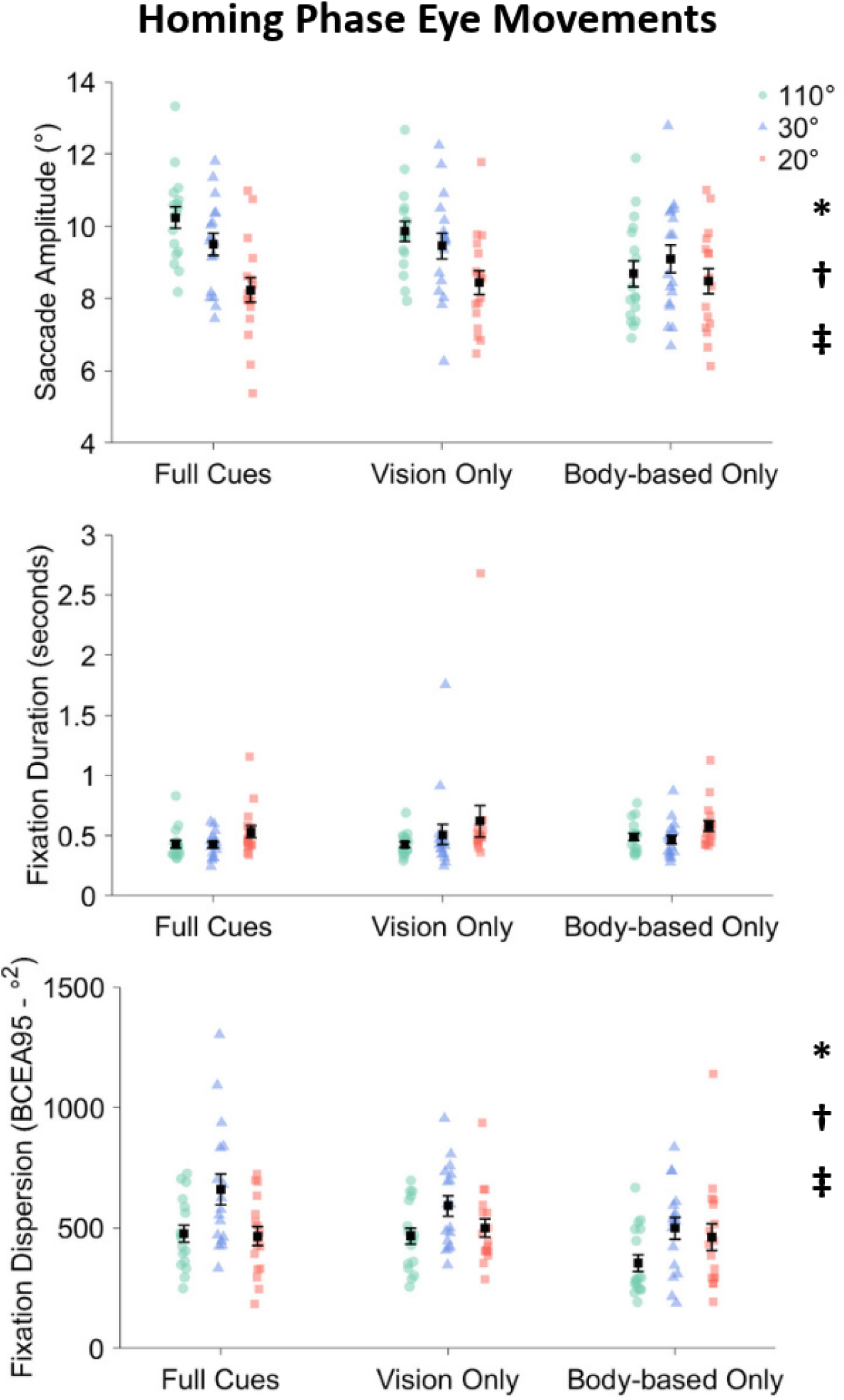
Homing phase eye movement metrics. Each data point represents a participant average. The black squares with error bars indicate group means ± SEM. An asterisk (*) denotes a significant main effect of group, a dagger (†) denotes a significant main effect of condition, and a double dagger (‡) denotes a significant intraction.

The average saccade amplitude differed significantly between the visual field groups, F(2, 48.00) = 4.25, p = .020, BF₀₁ = 0.791. The average saccade amplitude in the 20° group was 1.2° shorter than in the 110° group, t(48.01) = 2.75, p = .025. No other pairwise comparison was significant. The main effect of homing condition was also significant, F(2, 89.96) = 10.82, p < .001, BF₀₁ = 0.269. The average saccade amplitude in the Body-based Only condition was 0.6° shorter than in the Full Cues condition, t(91.82) = 4.49, p < .001, and 0.5° shorter than in the Vision Only condition, t(47.46) = 3.55, p = .002. No significant difference was observed between the Full Cues and Vision Only conditions. The interaction between visual field group and homing condition was also significant, F(4, 89.96) = 8.62, p < .001, BF₀₁ = 0.065. In the Full Cues condition, the average saccade amplitude in the 20° group was 2.0° shorter than in the 110° group, t(48.90) = 4.42, p < .001, and 1.3° shorter than in the 30° group, t(48.86) = 2.78, p = .015, but there was no significant difference between the 110° and 30° groups. In the Vision Only condition, the average saccade amplitude in the 20° group was 1.4° shorter than in the 110° group, t(48.25) = 3.06, p = .011, but no other pairwise comparison was significant. No group-level differences were observed in the Body-based Only condition.

*Fixation dispersion* (BCEA-95) differed significantly between visual field groups, F(2, 47.99) = 3.90, p = .027, BF₀₁ = 1.188. The average fixation dispersion in the 30° group was 149.93°² greater than in the 110° group, t(47.90) = 2.71, p = .028. No other pairwise comparisons were significant. The main effect of the homing condition was also significant, F(2, 63.30) = 11.86, p < .001, BF₀₁ = 0.021. The average fixation dispersion in the Body-based Only condition was smaller by 94.88°² than in the Full Cues condition, t(46.49) = 4.47, p < .001, and smaller by 80.08°² than in the Vision Only condition, t(61.87) = 4.21, p < .001. No significant difference was observed between the Full Cues and Vision Only conditions. The interaction between visual field group and homing condition was also significant, F(4, 63.33) = 2.72, p = .037, BF₀₁ = 22.200. In the Full Cues condition, fixation dispersion in the 30° group was greater by 181.03°² than in the 110° group, t(47.50) = 2.70, p = .019, and was greater by 193.08°² than in the 20° group, t(47.70) = 2.87, p = .018, but there was no significant difference between the 110° and 20° groups. The visual field groups did not significantly differ in the Vision Only or Body-based Only conditions.

The average *fixation duration* did not significantly differ between the visual field groups, F(2, 46.09) = 2.59, p = .086, BF₀₁ = 15.593, or between homing conditions, F(2, 79.91) = 1.33, p = .270, BF₀₁ = 82.663. There was also no significant interaction between visual field group and homing condition, F(4, 79.92) = 0.24, p = .917, BF₀₁ = 863.107.

### Landmark fixation

#### Encoding Phase

We expected peripheral vision restriction to reduce the efficiency of landmark acquisition, reflected by longer times to fixate all three landmarks, fewer landmarks fixated per trial, and less time spent fixating landmarks. Although the 20° group took longer to fixate all three landmarks, subsequent landmark fixation behavior was similar across visual field groups (Figure 6).

**Figure 6:**
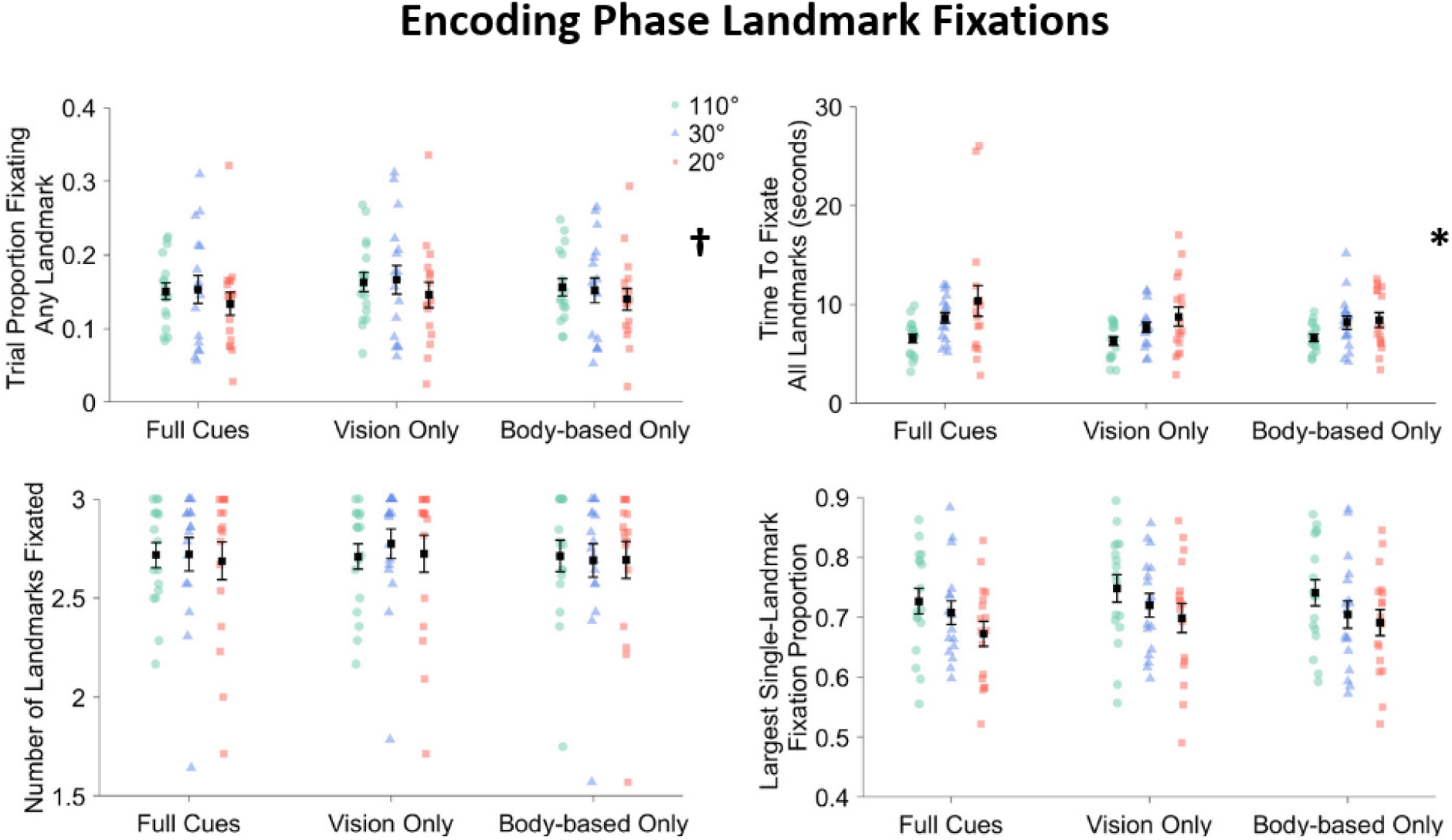
Encoding phase landmark fixations. Each data point represents a participant average. The black squares with error bars indicate group means ± SEM. An asterisk (*) denotes a significant main effect of group, and a dagger (†) denotes a significant main effect of condition.

The average *time taken to fixate all three landmarks* during the encoding phase differed significantly between the visual field groups, F(2, 47.65) = 4.13, p = .022, BF₀₁ = 0.834 (Figure 6). The time taken to fixate all three landmarks in the 20° group was 2.7 seconds longer than in the 110° group, t(47.64) = 2.83, p = .020. No other pairwise comparison was significant. The main effect of the homing condition was non-significant, F(2, 67.51) = 2.58, p = .084, BF₀₁ = 19.179, and the interaction between the visual field group and the homing condition was non-significant, F(4, 67.52) = 0.76, p = .556, BF₀₁ = 221.977.

The average proportion of the encoding phase spent fixating at least one landmark, number of landmarks fixated, and maximum single-landmark fixation proportion did not significantly differ across visual field groups (p ≥ .215, BF₀₁ ≥ 8.090 **Appendix**) (Figure 6). The proportion of the encoding phase spent fixating at least one landmark did significantly differ across homing conditions, F(2, 357.25) = 6.11, p = .002, BF₀₁ = 3.469 (see **Appendix**), but this main effect was non-significant for the other two measures (p ≥ .070, BF₀₁ ≥ 41.343). Additionally, there were no significant interactions between visual field and homing condition within these measures (p ≥ .698, BF₀₁ ≥ 973.848; **Appendix**).

#### Homing Phase

The average *maximum single-landmark fixation proportion* significantly differed between the visual field groups, F(2, 48.00) = 3.78, p = .030, BF₀₁ = 2.433 (Figure 7). The average maximum single-landmark fixation proportion during the homing phase in the 20° group was 10% smaller than in the 110° group, t(48.10) = 2.74, p = .026. No other pairwise comparison was significant. There was also a significant main effect of condition, F(1, 45.21) = 6.92, p = .012, BF₀₁ = 2.787, where the average maximum single-landmark fixation proportion in the Full Cues condition was 4% larger than in the Vision Only condition. There was no significant interaction between visual field group and homing condition, F(2, 45.21) = 1.01, p = .372, BF₀₁ = 33.556.

**Figure 7:**
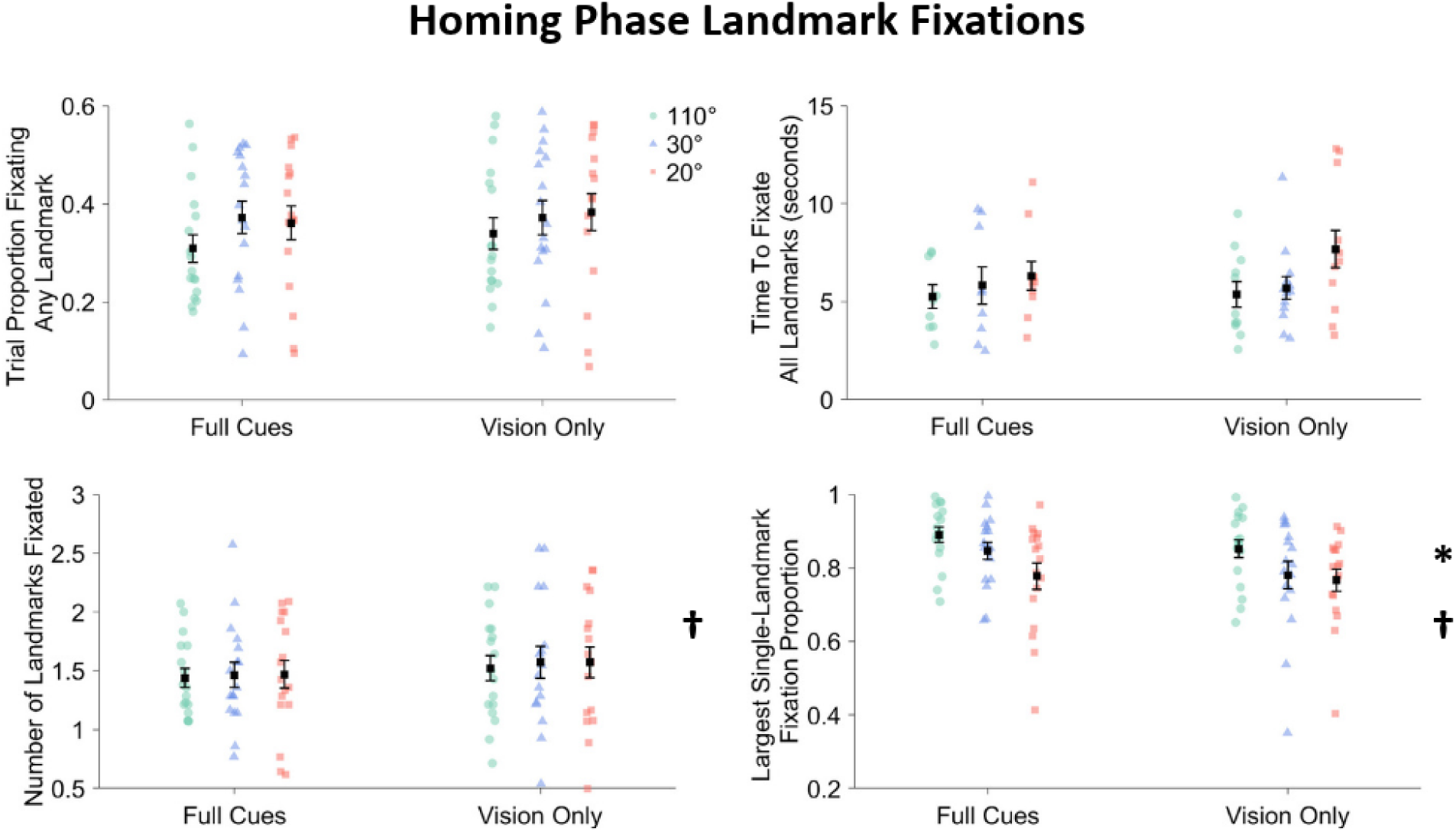
Homing phase landmark fixations. Each data point represents a participant average. The black squares with error bars indicate group means ± SEM. An asterisk (*) denotes a significant main effect of group, and a dagger (†) denotes a significant main effect of condition.

The *average proportion of the homing phase spent fixating at least one landmark*, *time taken to fixate all three landmarks*, and *number of landmarks fixated* did not significantly differ across visual field groups (p ≥ .213, BF₀₁ ≥ 2.041; **Appendix**). The average number of landmarks fixated significantly differed across the homing conditions, F(1, 172.90) = 5.57, p = .019, BF₀₁ = 3.484, where participants fixated an average of 0.10 more landmarks per trial in the Vision Only condition than in the Full Cues condition, but this main effect was non-significant for the other two measures (p ≥ .083, BF₀₁ ≥ 5.839). There were no significant interactions between visual field group and homing condition for any of these measures (p ≥ .218, BF₀₁ ≥ 5.615; **Appendix**).

### Navigation

We expected peripheral vision restriction to impair navigation performance. However, despite changes in eye movements and landmark acquisition, peripheral vision restriction did not significantly alter any of the measured navigation outcomes (p ≥ .150, BF₀₁ ≥ 3.842) (Figure 8). However, significant main effects of the homing condition were observed in each measure: Navigation error was lowest in the Full Cues condition, followed by the Vision Only and Body-based Only conditions. Additionally, path length was shortest with Full Cues. Interestingly, path efficiency and path curvature showed the opposite pattern: participants produced the most direct and least curved paths in the Body-based Only condition. Path jerk was lower with Full Cues than Vision Only, while movement speed variability was greater with Full Cues than Body-based Only. There were no significant interactions between visual field group and homing condition. See **Appendix** for the full navigation results.

**Figure 8:**
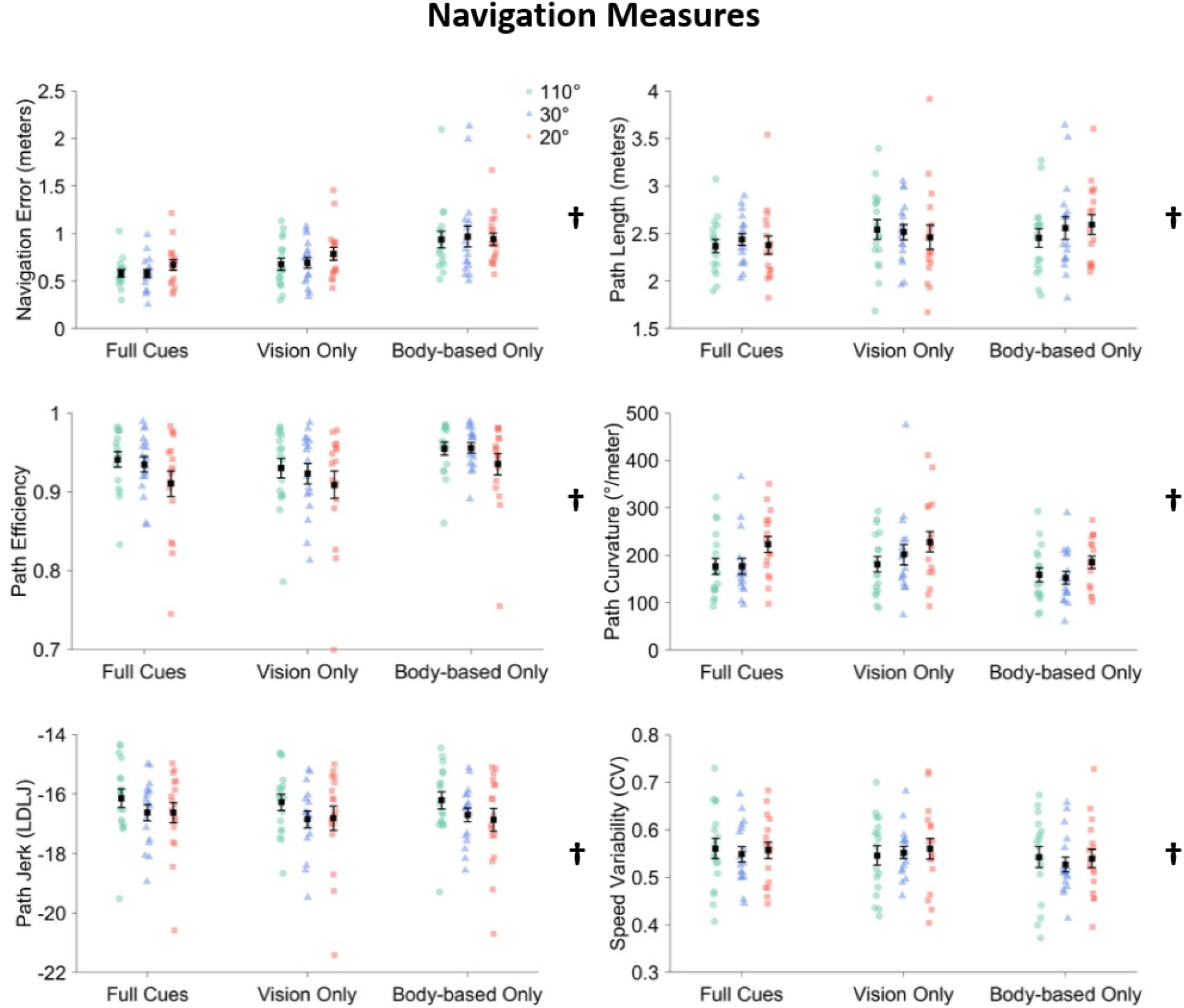
Navigation error and path metrics. Each data point represents a participant average. The black squares with error bars indicate group means ± SEM. A dagger (†) denotes a significant main effect of condition.

### Association between landmark fixation and navigation error

#### Encoding Phase

A 1-percentage-point increase in the proportion of time spent fixating at least one landmark during the encoding phase was associated with a 0.94 cm reduction in navigation error, F(1, 45.57) = 17.47, p < .001, BF₀₁ = 0.00001 (Figure 9). There was no interaction with visual field group, F(2, 51.15) = 0.24, p = .789, BF₀₁ = 79.337, indicating that this association was consistent across visual field groups.

**Figure 9:**
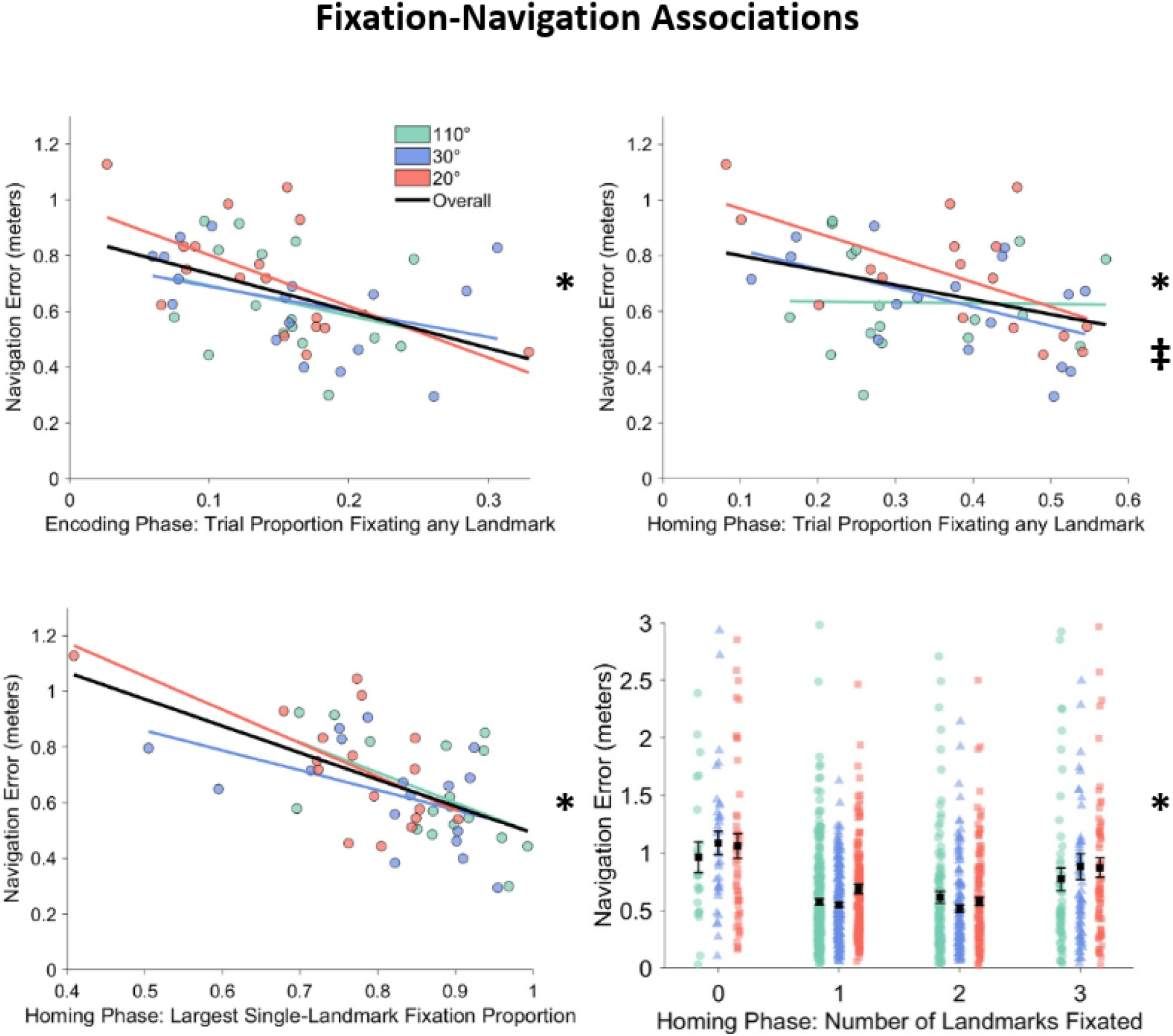
Association between landmark fixation and navigation error. In the correlations, each data point represents each participant average. In the encoding phase, this includes Full Cues, Vision Only, and Body-based Only. In the homing phase, this includes the Full Cues and Vision Only conditions, as there were no landmarks to fixate during homing in the Body-based Only condition. Participant averages are presented in the correlations for ease of viewing, but the trends are consistent with the full trial-level plots that can be found in the **Appendix (E)**. The ‘number of landmarks fixated’ plot includes each individual trial as a data point as this was specificed as a categorical variable in the analysis. An asterisk (*) denotes a significant main effect of landmark fixation measure, and a dagger (‡) denotes a significant interaction between the viewing measure and the visual field group.

The time taken to fixate all three landmarks and the maximum single-landmark fixation proportion were not associated with navigation error (p ≥ .064, BF₀₁ ≥ 1.876; **Appendix**), and there were no interactions with the visual field group (p ≥ .834, BF₀₁ ≥ 87.133; **Appendix**).

Navigation error was associated with the number of landmarks fixated during encoding, F(3, 21.77) = 5.66, p = .005, BF₀₁ = 0.011, but this effect was driven by the 11 trials in which no landmarks were fixated (zero: 11, one: 107, two: 338, three: 1592). After excluding these trials, the association was no longer significant, F(2, 53.91) = 1.73, p = .188, BF₀₁ = 11.386. There was also no interaction between the number of landmarks fixated and visual field group, F(4, 52.57) = 0.61, p = .660, BF₀₁ = 229.936.

#### Homing Phase

A 1-percentage-point increase in the overall proportion of the homing phase spent fixating at least one landmark was associated with a 0.20 cm reduction in navigation error, F(1, 49.55) = 6.00, p = .018, BF₀₁ = 0.379 (Figure 9). However, this association differed by visual field group, as indicated by a significant interaction between landmark fixation proportion and visual field group, F(2, 53.37) = 4.59, p = .014, BF₀₁ = 1.073. Landmark fixation was not associated with navigation error in the 110° group, F(1, 21.82) = 1.32, p = .263, but a 1-percentage-point increase was associated with a 0.37 cm reduction in the 30° group, F(1, 16.06) = 7.03, p = .017, and a 0.38 cm reduction in the 20° group, F(1, 18.91) = 7.40, p = .014.

The number of landmarks fixated during the homing phase was associated with navigation error, F(3, 30.40) = 13.11, p < .001, BF₀₁ = 0.00000001 (Figure 9). Unlike the encoding phase, there were a large number of trials in which no landmarks were fixated during the homing phase (zero: 112, one: 661, two: 391, three: 206), so instances in which no landmarks were fixated were retained for analysis. When no landmarks were fixated during homing, navigation error was greater by 0.38 m than when one landmark was fixated, t(17.77) = 4.94, p < .001, and by 0.42 m than when two landmarks were fixated, t(18.53) = 5.25, p < .001, but did not significantly differ from when three landmarks were fixated, t(29.43) = 1.89 p = .138. When one landmark was fixated, navigation error did not significantly differ from when two landmarks were fixated, t(340.00) = 1.20, p = .231. Navigation error when three landmarks were fixated was greater by 0.20 m than when one landmark was fixated, t(28.91) = 3.35, p = .007, and greater by 0.24 m than when two landmarks were fixated, t(26.85) = 3.90, p = .002. There was no interaction between the number of landmarks fixated and visual field group, F(6, 30.12) = 0.54, p = .771, BF₀₁ = 398.539, indicating that this pattern was consistent across groups.

A 1-percentage-point increase in the maximum single-landmark fixation proportion during homing was associated with a 0.27 cm reduction in navigation error, F(1, 27.97) = 20.28, p < .001, BF₀₁ = 0.00004 (Figure 9). There was no interaction between maximum single-landmark fixation proportion and visual field group, F(2, 27.90) = 1.29, p = .293, BF₀₁ = 19.902.

The time taken to fixate all three landmarks during homing was not associated with navigation error, F(1, 27.07) = 0.31, p = .584, BF₀₁ = 1.411. Although there was a significant interaction between time to fixate all three landmarks and visual field group, F(2, 26.53) = 4.44, p = .022, BF₀₁ = 0.039, there was no significant association within any group: 110° group, F(1, 17.05) = 3.74, p = .070; 30° group, F(1, 10.66) = 1.58, p = .236; 20° group, F(1, 15.66) = 1.03, p = .325.

## DISCUSSION

This study investigated how simulated peripheral visual field loss influenced the acquisition and use of visual landmark information during navigation by assessing eye movements, landmark fixation, and navigation performance during an ambulatory VR homing task. Consistent with our expectations, peripheral vision restriction altered visual search, with significantly shorter saccades, longer fixation durations, and a longer time taken to fixate all three landmarks during encoding. Despite these changes in eye-movement and landmark-acquisition behavior, we found no statistically significant differences in navigation accuracy or path characteristics across the visual field groups, and Bayesian analyses provided strong evidence against the main effect of the visual field group across all navigation measures. Greater landmark fixation during encoding was associated with reduced navigation error across all groups, whereas greater landmark fixation during homing was associated with reduced navigation error only in the 30° and 20° groups. During homing, navigation error was also lowest when participants fixated one or two landmarks, while a greater proportion of the trial spent fixating a single landmark was also associated with reduced navigation error. Together, these findings suggest that simulated peripheral vision loss reduced the efficiency with which landmark information was acquired but did not prevent participants from acquiring sufficient spatial information to support accurate navigation. Moreover, when landmarks could no longer be effectively monitored in peripheral vision, direct fixation on landmarks became more important for accurate navigation.

The changes in visual search observed in the present study are consistent with previous research. With increasing peripheral restriction, participants made shorter saccades, fixated longer, and took longer to locate all three landmarks during encoding (though the Bayes factor for the time to fixate all three landmarks during encoding was inconclusive). These results are consistent with behaviors during natural scene viewing and target detection tasks with simulated peripheral vision loss (Cornelissen et al., 2005; David et al., 2020; Nuthmann, 2014; Veerkamp et al., 2025, 2026). Importantly, these effects persisted during our task, in which the spatial configuration of the landmarks remained unchanged, providing participants with the opportunity to implicitly learn their geometric relationships. Even when the spatial structure of the environment was stable and predictable, restricting peripheral vision continued to constrain how efficiently participants could sample visual information. These findings indicate that knowledge of where objects are located is not sufficient for effective visual search, and that peripheral vision remains necessary for efficiently locating objects and guiding eye movements.

In contrast with previous work, restricting peripheral vision did not impair navigation in the present study. The main effect of the visual field group was non-significant and the accompanying Bayes factors provided strong evidence in support of the null hypothesis across all navigation measures. Studies using pinhole goggles and gaze-contingent visual-field restrictions have reported navigation impairments across a range of visual-field sizes and environments (Barhorst-Cates et al., 2016, 2019; Fortenbaugh et al., 2007; Hassan et al., 2007; Yamamoto & Philbeck, 2012). One explanation for this discrepancy is that the virtual environment in the present task allowed participants to acquire sufficient spatial information despite restricted vision. Consistent with this interpretation, navigation error was lowest when participants fixated just one or two landmarks, suggesting that accurate homing did not require participants to acquire information from all available landmarks. Although unexpected, this finding is consistent with Newman and McNamara (2022), who found that access to four landmarks did not consistently improve navigation compared with subsets of two landmarks in their immersive VR homing task, even when participants were instructed to use landmark configurations to remember the home location. In relation to this, during homing, viewing 1 or 2 landmarks was associated with lower navigation error than viewing 0 or 3 landmarks, and a greater proportion of the trial spent fixating a single landmark was also associated with lower navigation error. This suggests that the spatial localization within a moderately sparse environment was optimal when directing visual attention to a subset of the full landmark arrangement – a behavior less affected by peripheral visual field loss. Together, these findings suggest that successful navigation depends on acquiring sufficient, rather than maximal, spatial information. This may also explain why navigation impairments with peripheral vision loss have been observed in more complex environments containing larger numbers of landmarks, more extensive layouts, and ground-level obstacles (Fortenbaugh et al., 2007; Hassan et al., 2007). In these environments, additional landmarks provide unique spatial information and geometric relationships that cannot be extracted from a subset of cues, potentially making navigation more susceptible to the effects of peripheral vision loss.

Although peripheral vision restriction had limited effects on landmark fixation, it changed the relationship between landmark fixation and navigation accuracy. During encoding, a greater proportion of the trial spent fixating any of the three landmarks was associated with lower navigation error across all visual field groups, suggesting that direct fixation facilitated the initial acquisition of spatial information regardless of peripheral vision. This finding is consistent with Kiefer et al. (2014), who reported that greater fixation on spatially informative landmarks was associated with more accurate self-localization. During the homing phase, however, greater landmark fixation was associated with lower navigation error in the 30° and 20° visual-field groups only (although the Bayes factor for this interaction was inconclusive). Participants with unrestricted peripheral vision did not show a significant relationship between direct landmark fixation and navigation accuracy, whereas participants with restricted peripheral vision showed significantly lower navigation error with greater direct landmark fixation. This difference is consistent with evidence that peripheral vision supports the perception and localization of scene features beyond the current point of fixation (Lleras et al., 2022; Torralba et al., 2006; Wijntjes & Rosenholtz, 2018). More broadly, peripheral vision allows task-relevant information to be monitored without direct fixation during complex visuomotor behaviors such as driving and sport, while visual attention is directed elsewhere (Vater et al., 2020, 2022). Our findings suggest a similar role for peripheral vision during navigation, allowing landmarks to be effectively used to locate oneself in the environment even when they are not directly fixated.

The preservation of navigation despite slower landmark acquisition suggests that restricting peripheral vision primarily influenced the efficiency, rather than the success, of acquiring spatial information. Participants generated significantly smaller saccades as peripheral vision was restricted during both encoding and homing, consistent with previous studies of simulated peripheral vision loss (Asfaw et al., 2020; Cornelissen et al., 2005; David et al., 2020; Foulsham et al., 2011; Nuthmann, 2014; Veerkamp et al., 2025, 2026). Importantly, these differences were observed only in the Full Cues and Vision Only conditions during homing, when visual landmarks were available to support navigation. Participants with restricted peripheral vision also took significantly longer to fixate all three landmarks, indicating that spatial information was acquired more slowly (the Bayes factor for this effect was inconclusive). However, they ultimately spent a similar proportion of the trial fixating landmarks and fixated a similar number of landmarks across visual-field conditions, as evidenced by strong Bayes factor support for the null hypothesis in both the encoding and homing phases. Taken together, these findings suggest that less efficient visual sampling was accompanied by longer acquisition times, with participants ultimately acquiring a similar amount of information across visual-field conditions for navigation. Peripheral vision therefore appears to facilitate the efficiency of spatial information acquisition rather than determine whether sufficient information was ultimately acquired for accurate navigation.

One finding that differed from previous studies was the pattern of fixation dispersion. Previous work has reported reduced fixation dispersion with increasing peripheral vision restriction (Asfaw et al., 2020; Foulsham et al., 2011), whereas participants in the present study exhibited significantly greater fixation dispersion in the 30° group during homing. This unexpected increase may reflect a compensatory search strategy: the 30° aperture may have retained sufficient peripheral information to support broader visual exploration, while also requiring participants to redirect gaze toward information that fell outside the restricted field. The narrower 20° aperture may have imposed a stronger constraint on visual exploration, limiting the extent to which participants could broaden their search while maintaining effective visual sampling. This pattern suggests that peripheral vision restriction does not necessarily produce a linear reduction in visual exploration. Instead, different degrees of visual-field restriction may elicit qualitatively different strategies for sampling the visual environment. However, the Bayes factor for this effect was inconclusive, and these explanations should be interpreted as speculative. Future work with a larger sample is therefore needed to examine fixation dispersion during navigation in environments of varying spatial complexity and to test this potential explanation.

Manipulating the sensory cues available for navigation also revealed important differences in how participants controlled their homing movements (**Figure 8**). Participants in the Body-based Only condition generated more direct and less curved homing paths than when visual landmarks were available, despite exhibiting poorer navigation accuracy. This dissociation suggests that body-based cues supported a more consistent, preplanned route, whereas visual landmarks facilitated online updating of movement during homing. The Body-based Only condition was also characterized by smaller saccades and reduced fixation dispersion, consistent with reduced visual sampling when informative visual feedback was unavailable. Finally, despite an identical visual scene, participants in the Vision Only condition fixated a greater number of landmarks than in the Full Cues condition, whereas participants in the Full Cues condition devoted a greater proportion of landmark viewing to a single landmark. Additionally, the average number of landmarks viewed during homing was 0.1 greater in Vision Only compared to Full Cues. These results suggests that when body-based cues were unavailable, participants broadened their visual sampling across landmarks, whereas the availability of both cue types allowed them to rely more selectively on individual landmarks. However, the Bayes factors did not fully support the inferential statistics for the effect of homing condition on maximum single-landmark fixation proportion and on the number of landmarks viewed. Therefore, this interpretation is largely speculative and requires further investigation.

## LIMITATIONS

First, although peripheral vision loss commonly occurs in clinical conditions such as glaucoma and retinitis pigmentosa, the present gaze-contingent simulation was not intended to replicate the visual experience of these populations. Rather than modelling disease-specific visual field defects, the simulation systematically manipulated the amount of peripheral visual information available during visual exploration in healthy young adults. Consequently, the findings should not be generalized directly to individuals with pathological peripheral vision loss, who may exhibit long-term sensory, oculomotor, and behavioral adaptations that are not captured by an acute simulation. Second, the present task involved homing within a relatively simple environment containing only three proximal landmarks. As discussed above, this likely reduced the amount of spatial information required to support successful navigation and may explain why restricting peripheral vision altered visual search and landmark acquisition without impairing navigation performance. Future studies should therefore examine more complex environments containing larger numbers of landmarks, greater landmark spacing, and natural obstacles to determine whether increasing the spatial information demands of navigation alters the effects of peripheral vision restriction on landmark acquisition and navigation performance. Finally, although the present study identified non-linear changes in fixation dispersion with simulated peripheral vision loss, the mechanisms underlying these changes remain unclear. Future studies should determine whether these differences reflect compensatory visual-search strategies, characteristics of the task environment, or other aspects of oculomotor control under restricted peripheral vision.

## CONCLUSION

Simulated peripheral vision loss altered visual search and slowed the acquisition of landmark information without impairing navigation accuracy or homing-path characteristics during a simple landmark-based homing task. Although participants ultimately acquired sufficient landmark information to navigate accurately across all visual-field conditions, restricting peripheral vision changed how landmark information contributed to navigation. Under unrestricted viewing, direct landmark fixation during homing was not associated with navigation accuracy, suggesting that peripheral vision provided sufficient spatial information to support accurate self-localization. In contrast, when peripheral vision was restricted, greater landmark fixation was associated with lower navigation error, consistent with greater reliance on direct fixation to acquire spatial information. Together, these findings suggest that peripheral vision facilitates the efficient acquisition and use of landmark information during navigation by allowing spatially relevant landmarks to be monitored without direct fixation. The effects of peripheral vision loss on navigation may therefore depend not only on the amount of spatial information available, but also on how efficiently that information can be acquired and used during navigation.

## ACKNOWLEDGEMENTS

The authors would like to thank Harry Reid, Jarem Eastman, Kento Nohara, and Alejandro Martinez for assisting in data collection.

## APPENDIX

## A) Encoding Phase Main Effects of Condition

### Eye movements

The average fixation duration in the Full Cues condition was 0.02 seconds longer than in the Vision Only condition, t(176.86) = 3.86, p < .001. The Body-based Only condition did not significantly differ from the Vision Only condition, t(256.24) = 2.19, p = .060, or the Full Cues condition, t(1293.86) = 1.84, p = .067. Given that the homing condition manipulation occurred after encoding, this is unlikely to reflect a true consequence of the homing condition during encoding.

### Landmark Fixations

On average, participants in the Vision Only condition spent 1.2% more of the encoding phase fixating landmarks than participants in the Full Cues condition, t(502.60) = 3.43, p = .002, and 0.9% more of the encoding phase fixating landmarks than in the Body-based Only condition, t(197.20) = 2.38, p = .037. The proportion of the encoding phase spent fixating at least one landmark did not significantly differ between the Full Cues and Body-based Only conditions, t(604.20) = 0.95, p = .342. Although statistically significant, these differences were small, with the Vision Only condition differing from the Full Cues and Body-based Only conditions by only 1.2% and 0.9% of the encoding phase, respectively.

## B) Non-significant Landmark fixations

### Encoding Phase

The *proportion of the encoding phase spent fixating at least one landmark* did not significantly differ between the visual field groups, F(2, 48.01) = 0.43, p = .653, BF₀₁ = 8.090, but did significantly differ across the homing conditions, F(2, 357.08) = 6.11, p = .002, BF₀₁ = 3.469 (**Appendix A**). The interaction between visual field group and homing condition was non-significant, F(4, 357.40) = 0.28, p = .888, BF₀₁ = 1340.333.

The average *number of landmarks fixated* during the encoding phase did not significantly differ between the visual field groups, F(2, 48.06) = 0.02, p = .976, BF₀₁ = 21.485, or across the homing conditions, F(2, 1360.34) = 1.01, p = .364, BF₀₁ = 110.861. There was no significant interaction between group and condition, F(4, 1425.91) = 0.55, p = .698, BF₀₁ = 973.848.

The average *maximum single-landmark fixation proportion* during the encoding phase did not significantly differ between the visual field groups, F(2, 48.00) = 1.59, p = .215, BF₀₁ = 8.785, or between homing conditions, F(2, 900.45) = 2.66, p = .070, BF₀₁ = 41.343. The interaction between the visual field group and homing condition was also non-significant, F(4, 910.19) = 0.26, p = .903, BF₀₁ = 1395.845.

### Homing Phase

The average *proportion of the homing phase spent fixating at least one landmark* did not significantly differ between visual field groups, F(2, 48.00) = 0.71, p = .496, BF₀₁ = 9.317, or across homing conditions, F(1, 427.91) = 3.01, p = .083, BF₀₁ = 7.307. The interaction between visual field group and homing condition was also non-significant, F(2, 427.82) = 0.92, p = .401, BF₀₁ = 37.437.

The average *time taken to fixate all three landmarks* during the homing phase did not significantly differ between visual field groups, F(2, 34.85) = 1.62, p = .213, BF₀₁ = 2.041, or across homing conditions, F(1, 178.85) = 0.01, p = .908, BF₀₁ = 5.839. Additionally, the interaction between visual field group and homing condition was also non-significant, F(2, 176.54) = 1.54, p = .218, BF₀₁ = 5.615.

The average *number of landmarks fixated* during the homing phase did not differ between visual field groups, F(2, 47.87) = 0.04, p = .961, BF₀₁ = 23.653, but a significant difference was observed across the homing conditions, F(1, 172.90) = 5.57, p = .019, BF₀₁ = 3.484. Participants fixated an average of 0.10 more landmarks per trial in the Vision Only condition than in the Full Cues condition. There was no significant interaction between visual field group and the homing condition, F(2, 172.85) = 0.02, p = .981, BF₀₁ = 57.786.

### Association between landmark fixation and navigation error

The time taken to fixate all three landmarks during the encoding phase was not associated with navigation error, F(1, 59.29) = 3.57, p = .064, BF₀₁ = 1.876, and there was no interaction with visual field group, F(2, 54.67) = 0.18, p = .834, BF₀₁ = 202.774.

The maximum single-landmark fixation proportion during encoding was not associated with navigation error, F(1, 57.68) = 1.15, p = .289, BF₀₁ = 8.811, and there was no interaction with group, F(2, 60.23) = 0.15, p = .863, BF₀₁ = 87.13.

## C) Navigation analysis

Restricting peripheral vision did not affect navigation error (Figure 3). Navigation error did not significantly differ between the visual field groups, F(2, 47.93) = 0.47, p = .630, BF₀₁ = 36.715. A significant main effect of the homing condition was observed, F(2, 56.78) = 25.38, p < .001, BF₀₁ = 0.00000004. Navigation error in the Full Cues condition was 0.11 meters smaller than in the Vision Only condition, t(109.36) = 3.26, p = .002, and 0.34 meters smaller than in the Body-based Only Condition, t(49.31) = 7.03, p < .001. Additionally, navigation error in the Vision Only condition was 0.23 meters smaller than in the Body-based Only condition, t(47.28) = 4.60, p < .001. There was no interaction between visual field group and homing condition, F(4, 56.81) = 0.35, p = .844, BF₀₁ = 447.953.

*Path length* did not differ between the visual field groups (Figure 3). There was no main effect of group, F(2, 47.83) = 0.08, p = .920, BF₀₁ = 24.854. A significant main effect of the homing condition was observed, F(2, 66.60) = 7.50, p = .001, BF₀₁ = 1.312. Path length in the Full Cues condition was 0.11 meters shorter than in the Vision Only condition, t(84.58) = 2.80, p = .013, and 0.14 meters shorter than in the Body-based Only condition, t(78.46) = 3.64, p = .001. There was no significant difference in path length between the Vision Only and Body-based Only conditions, t(47.55) = 0.76, p = .451. There was no interaction between visual field group and homing condition, F(4, 66.64) = 1.38, p = .249, BF₀₁ = 195.504.

*Path efficiency* did not differ between the visual field groups (Figure 3). There was no main effect of group, F(2, 47.91) = 1.17, p = .319, BF₀₁ = 6.238. A significant main effect of the homing condition was observed, F(2, 141.83) = 22.10, p < .001, BF₀₁ = 0.000003. Path efficiency in the Body-based Only condition was greater by 3% than in the Vision Only condition, t(74.53) = 6.38, p < .001, and greater by 2% than in the Full Cues condition, t(157.07) = 5.33, p < .001. Additionally, path efficiency in the Full Cues condition was greater by 1% than in the Vision Only condition, t(178.80) = 2.24, p = .026. There was no significant interaction between visual field group and homing condition, F(4, 141.81) = 0.69, p = .601, BF₀₁ = 681.851.

*Path curvature* did not differ between visual field groups (Figure 3). There was no main effect of group, F(2, 47.93) = 1.97, p = .150, BF₀₁ = 4.994. A significant main effect of the homing condition was observed, F(2, 92.65) = 14.51, p < .001, BF₀₁ = 0.003. Participants in the Body-based Only condition took less curved paths by 38.33 °/meter than those in the Vision Only condition, t(50.01) = 5.18, p < .001, and took less curved paths by 26.76 °/meter than those in the Full Cues condition, t(203.21) = 4.17, p < .001. There was no significant difference in path curvature between the Full Cues and Vision Only condition, t(92.55) = 1.79, p = .077. The interaction between visual field group and homing condition was non-significant, F(4, 92.64) = 0.96, p = .436, BF₀₁ = 393.524.

*Path jerk* did not differ between visual field groups (Figure 3). There was no main effect of the visual field group, F(2, 47.98) = 1.03, p = .367, BF₀₁ = 3.842. A significant main effect of the homing condition was observed, F(2, 87.57) = 4.87, p = .010, BF₀₁ = 13.066. Path jerk in the Full Cues condition was smaller (LDLJ = 0.18) than in the Vision Only condition, t(92.31) = 2.83, p = .017. Path jerk in the Body-based Only condition did not significantly differ from the Full Cues condition, t(69.22) = 1.91, p = .120, or the Vision Only condition, t(47.79) = 0.66, p = .516. There was no significant interaction between visual field group and homing condition, F(4, 87.56) = 0.45, p = .772, BF₀₁ = 659.905.

Movement speed variability did not differ between visual field groups (Figure 3). There was no main effect of group, F(2, 47.96) = 0.10, p = .906, BF₀₁ = 26.885, but a significant main effect of the homing condition was observed, F(2, 47.01) = 3.52, p = .038, BF₀₁ = 17.727. Movement variability in the Full Cues condition was greater (coefficient of variability = 0.02) than in the Body-based Only condition, t(48.67) = 2.55, p = .042. Movement speed variability in the Vision Only condition did not significantly differ with the Full Cues condition, t(47.20) = 0.31, p = .756, or Body-based Only conditions, t(45.51) = 2.06, p = .091. There was no significant interaction between the visual field group and homing condition, F(4, 47.01) = 0.47, p = .760, BF₀₁ = 831.718.

## D) Non-significant post-hoc comparisons

### Encoding Phase Saccade Amplitude

The average saccade amplitude did not significantly differ between the 110° and 30° groups, t(47.99) = 1.74, p = .088.

### Encoding Phase Fixation Duration

The average fixation duration did not significantly differ between the 30° and 110° groups, t(48.58) = 0.06, p = .956.

### Homing Phase Saccade Amplitude

The average saccade amplitude in the 30° group did not significantly differ from the 20° group, t(48.06) = 2.21, p = .064, or the 110° group, t(47.94) = 0.55, p = .587. The average saccade amplitude did not significantly differ between the Full Cues and Vision Only conditions, t(120.10) = 0.57, p = .571. In the Full Cues condition, there was no significant difference between the 110° and 30° groups, t(48.67) = 1.64, p = .107. In the Vision Only condition, the average saccade amplitude in the 30° group did not significantly differ from the 20° group, t(48.47) = 2.17, p = .070, or the 110° group, t(47.82) = 0.89, p = .380. In the Body-based Only condition, there were no significant differences in saccade amplitude between the visual field groups, t(48.23) ≤ 1.25, p ≥ .652.

### Homing Phase Fixation Dispersion

Fixation dispersion in the 20° group did not significantly differ from the 30° group, t(48.06) = 1.95, p = .114, or the 110° group, t(48.00) = 0.75, p = .455. Fixation dispersion did not significantly differ between the Full Cues and Vision Only conditions, t(96.99) = 0.81, p = .419. In the Full Cues condition, there was no significant difference between the 110° and 20° groups, t(47.74) = 0.18, p = .859. In the Vision Only condition, there were no significant differences in fixation dispersion between the visual field groups, t(49.81) ≤ 2.23, p ≥ .079. In the Body-based Only condition, there were no significant differences in fixation dispersion between any visual field group, t(47.74) ≤ 2.28, p ≥ .081.

### Encoding Phase Time to Fixate all three landmarks

the average time taken to fixate all three landmarks during encoding in the 30° group did not significantly differ from the 20° group, t(47.78) = 1.00, p = .320, or the 110° group, t(47.53) = 1.83, p = .148.

## E) Trial level associations between landmarks viewing and navigation error

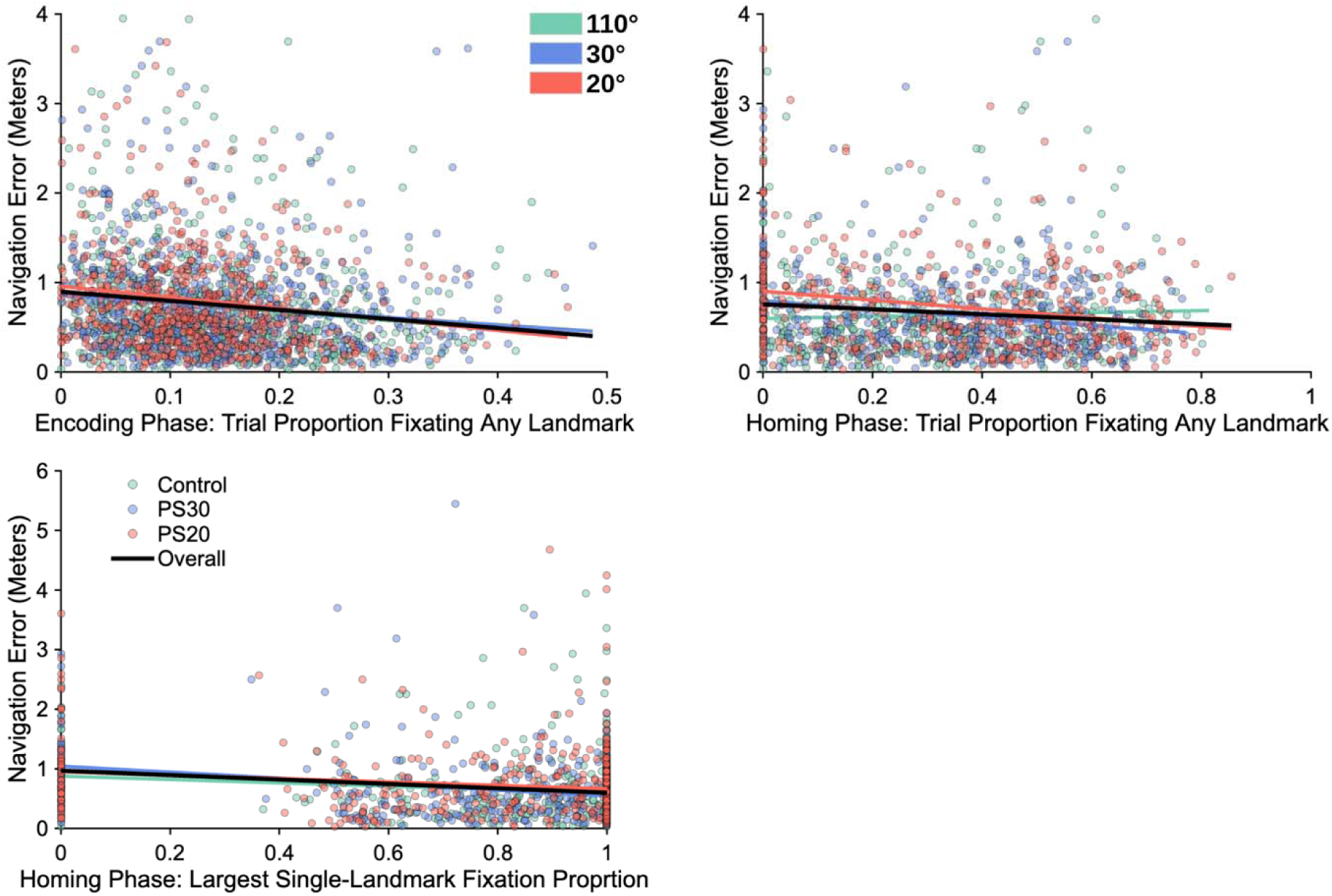

**Note:** Association between landmark fixation and navigation error at the individual trial level. In the encoding phase, this includes Full Cues, Vision Only, and Body-based Only. In the homing phase, this includes the Full Cues and Vision Only conditions, as there were no landmarks to fixate during homing in the Body-based Only condition.

